# Genome-Wide Analysis Reveals an Immune-Response-Like Transcriptional Program in Aluminum-Exposed *Arabidopsis thaliana* Roots

**DOI:** 10.64898/2026.11.30.770132

**Authors:** Lifang Zhang, Xinyi Bao, Yili Ding, Mojtaba Tabandeh, Farwa Basit, Vishwa Deepak

**Affiliations:** Osteoimmunology, Computational Biology & Drug Discovery Research Group, Department of Biology, College of Science, Mathematics and Technology, Wenzhou-Kean University, 88 Daxue Road, Wenzhou 325060, China; Dorothy and George Hennings College of Science, Mathematics and Technology, Kean University, 1000 Morris Ave, Union, NJ 07083, USA; Department of Chemistry, College of Science, Mathematics and Technology, Wenzhou-Kean University, 88 Daxue Road, Wenzhou 325060, China; International Frontier Interdisciplinary Research Institute (IFIRI) of Wenzhou-Kean University, Wenzhou 325060, China

**Author notes:** **Correspondence:** Vishwa Deepak, Ph.D.; Farwa Basit, Ph.D.

**Keywords:** *Arabidopsis thaliana*, aluminum stress, transcriptomics, plant immunity, gene-set enrichment, elicitor responses, rapid stress response element (RSRE)

## Abstract

Previous transcriptomic studies of aluminum (Al) stress have largely focused on toxicity and tolerance, leaving its relationship with plant immune-response signatures poorly understood. We examined genome-wide transcriptional responses in two public *Arabidopsis thaliana* root RNA-sequencing datasets (25 µM AlCl₃ for 3 h and 10 µM AlCl₃ for 6 h). Gene Ontology analysis highlighted hypoxia- and defense-related responses at 3 h. Core defense/immune genes were preferentially upregulated in both datasets (odds ratios of 2.76 and 1.95), with enrichment persisting after expression stratification and exclusion of selected hypoxia- and oxidative-stress-associated genes. Immune-associated genes, including *BIK1*, *PBL2*, *WRKY33*, and *CERK1*, were significantly upregulated in both experiments.

Among common elicitor-upregulated genes excluding core immunity response (CIR) members, 84.7% and 43.7% were upregulated, compared with 21.4% and 21.3% of genes outside these reference sets. Nine CIR genes were upregulated in both datasets, with no preferential upregulation relative to other common elicitor-responsive genes. Cross-stress comparisons revealed varying degrees of transcriptional similarity with elicitor and abiotic stress responses. The rapid stress response element (RSRE) was enriched among genes jointly upregulated by Al and flg22. Together, these findings reveal an immune-response-like transcriptional program in aluminum-exposed *Arabidopsis* roots.

## 1. Introduction

Aluminum (Al) toxicity is a major constraint to plant growth in acidic soils, where soluble Al species inhibit root elongation and disrupt root development. In *Arabidopsis thaliana*, Al resistance involves several well-characterized mechanisms, particularly the release of organic acids that reduce Al toxicity in the rhizosphere. The transcription factor sensitive to proton rhizotoxicity 1 (STOP1) regulates the expression of aluminum-activated malate transporter 1 (*ALMT1*) and the multidrug and toxic compound extrusion (MATE) family citrate transporter *AtMATE* (AT1G51340). These transporters contribute to Al resistance through malate and citrate exudation [1,2]. Additional regulatory mechanisms include the negative regulation of Al resistance by transition zone 1 (TZ1) through interactions with aconitases [3]. *ALMT1* expression is also regulated by calmodulin-like 24 (CML24), calmodulin-binding transcription activator 2 (CAMTA2), and WRKY46 [4]. Although these findings have advanced our understanding of Al resistance, Al exposure also induces broader transcriptional responses whose relationships to other plant stress pathways remain incompletely understood.

Plant responses to abiotic stresses and microbial signals involve partially overlapping transcriptional and signaling pathways. Pattern-triggered immunity (PTI) is initiated by the recognition of microbial or endogenous molecular patterns by cell-surface receptors and involves changes in calcium signaling, reactive oxygen species production, and gene expression. Abiotic stresses, including hypoxia, also induce distinct sensing and transcriptional response programs that intersect with broader stress signaling [5]. Several regulatory components associated with plant defense, including WRKY transcription factors, participate in responses to environmental stresses [6]. Examining shared and distinct transcriptional responses to abiotic stresses and immune elicitors can provide important insights into the relationship between environmental stress and plant immunity.

Comparative transcriptomic studies have provided insights into these relationships. Bjornson et al. [7] demonstrated that early transcriptional responses to diverse immune elicitors in *Arabidopsis* include a substantial general stress response (GSR) component, whereas a smaller core immunity response (CIR) comprises genes more selectively associated with pattern-triggered immunity. Yang et al. [8] reported contrasting transcriptional responses of intracellular immune receptor genes to biotic and abiotic stresses, while broader transcriptomic comparisons identified both shared and stress-dependent responses [9]. Connections between abiotic stress tolerance and immune-associated processes are also evident at the level of individual genes. For example, Lakshmanan et al. [10] demonstrated that foliar treatment with the bacterial elicitor flg22 induced root *ALMT1* expression and promoted the recruitment of beneficial rhizobacteria. These observations illustrate how components involved in Al tolerance can also participate in plant responses to microbial signals.

Previous transcriptomic studies have demonstrated that Al exposure affects diverse biological processes beyond organic acid exudation. Kumari et al. [11] identified transcriptional changes associated with oxidative stress, cell wall processes, and cellular metabolism in Al-treated *Arabidopsis* roots. Ojeda-Rivera et al. [12] examined shared and stress-specific transcriptional responses to Al toxicity, low pH, iron excess, and phosphate limitation, including STOP1-associated regulatory processes. Earlier comparative transcriptomic work by Zhao et al. [13] identified general and stress-specific transcriptional responses to Al and other rhizotoxic ions. More recent studies have investigated TZ1-dependent regulation of Al resistance and CML24-mediated control of *ALMT1* expression [3,4]. Jin et al. [14] also reported increased expression of pathogen defense-associated genes following ionic Al exposure in *Arabidopsis*. More recently, Yao et al. [15] examined transcriptomic responses to Al and flg22 in grapevine leaves, focusing on alternative splicing. Despite these findings, the extent to which Al-responsive genes in *Arabidopsis* roots overlap with those induced by immune elicitors remains poorly understood. Comparing Al-responsive genes with previously established immune-response gene sets may help distinguish immune-associated transcriptional responses from general stress responses.

Notably, Al was not among the abiotic stresses examined by Bjornson et al. [7] in defining the core immunity response. To the best of our knowledge, a systematic genome-wide comparison of Al-responsive transcription with established immune-elicitor responses in *Arabidopsis* roots has not been reported.

In the present study, we analyzed two publicly available *Arabidopsis* root RNA-sequencing datasets representing distinct Al treatments and root sampling regions. These comprised root-tip segments exposed to 25 µM AlCl₃ for 3 h (Al-A; GSE189946) [3] and roots exposed to 10 µM AlCl₃ for 6 h (Al-B; GSE147350) [4]. We characterized genome-wide transcriptional responses and examined the representation of defense- and immune-associated genes using Gene Ontology (GO) annotations and a predefined core defense/immune gene catalog. This GO-derived core defense/immune gene catalog is distinct from the smaller, literature-defined CIR gene set reported by Bjornson et al. [7]. We further compared Al-responsive genes with published common elicitor-upregulated and CIR gene sets, evaluated transcriptional similarities with additional abiotic and immune-elicitor treatments, and examined the occurrence of a rapid stress response element (RSRE) sequence in upstream genomic regions. Our objective was to systematically characterize immune-associated transcriptional responses to Al exposure and investigate their relationship with established immune-elicitor responses. Through this genome-wide approach, we sought to broaden our understanding of the relationship between Al stress and plant immunity.

## 2. Materials and Methods

### 2.1. Transcriptomic Datasets and Experimental Design

We analyzed two publicly available RNA-sequencing (RNA-seq) datasets from aluminum (Al)-treated *Arabidopsis thaliana* roots (Table 1). GSE189946 (Al-A) [3] comprised approximately 0.5-cm root tips from 7-day-old Col-0 seedlings exposed to 25 µM AlCl₃ or control conditions for 3 h, with three biological libraries per treatment. GSE147350 (Al-B) [4] comprised roots from 6-day-old wild-type (WT) and *cml24-2* seedlings exposed to 10 µM AlCl₃ (pH 5.0) or control conditions for 6 h, with two biological libraries per genotype–treatment combination. The WT Al response was estimated using a factorial model fitted to all eight libraries. The datasets were analyzed separately because of differences in experimental conditions and design.

**Table 1.** Characteristics, experimental conditions, and analytical roles of the transcriptomic datasets included in this study.

| **Accession** | **Biological Material and Genotype** | **Treatment** | **Duration** | **Biological Replication** | **Platform** | **Comparison Role** | **Key Limitation** |
|---|---|---|---|---|---|---|---|
| GSE189946 | Col-0 seedling root tips | 25 µM AlCl<sub>3</sub> vs. control | 3 h | 3 per arm | RNA-seq | Al-A, primary Al contrast | Root-tip sampling; related research-group origins |
| GSE147350 | Columbia WT seedling roots; *cml24-2* also modeled | 10 µM AlCl<sub>3</sub> vs. control | 6 h | 2 per genotype × treatment | RNA-seq | Al-B, factorial WT Al contrast | Two WT libraries per arm; shared factorial dispersion |
| GSE213557 | Col-0 seedling roots (analyzed subset) | 100 nM flg22 vs. mock within +Fe (75 µM Fe) or −Fe (50 µM FerroZine) | 24 h | 3 per iron × flg22 condition (12 WT libraries) | RNA-seq deposited counts | Root flg22 under two iron conditions | Restricted deposited gene universe |
| GSE270950 | Seedling roots; endodermis-targeted FLS2 expression | 1 µM flg22 vs. water | 30, 120, 480 min | 3 per genotype × treatment × time | RNA-seq deposited counts | Whole-root flg22 responses following endodermis-targeted FLS2 signaling | Whole-root RNA-seq; receptor expression targeted to endodermis |
| GSE87215 | Col-0 seedling roots | Chito-oligomers, cellobiose, oligogalacturonides; treatment concentrations not independently verified for the analyzed contrasts | 25 min | 3 per treatment; 3 shared controls | ATH1 microarray | Microbial elicitor and DAMP contrasts | Duration confounded with processing date |
| GSE87216 | Col-0 seedling roots | Chito-oligomers, cellobiose, oligogalacturonides; treatment concentrations not independently verified for the analyzed contrasts | 3 h | 3 per treatment; 3 shared controls | ATH1 microarray | Microbial elicitor and DAMP contrasts | Duration confounded with processing date |
| GSE108751 | Col-4 seedling roots | 6 µM Al; 3 µM Cd; 1.3 µM Cu; 10 mM NaCl | 24 h | 3 two-color arrays per stress | Agilent two-color microarray GPL7299 | Supplementary Al and abiotic-stress comparisons | Deposited expression ratios; control pH and channel reuse could not be confirmed |
| GSE142747 | WT leaves | *Pst* D36E (OD<sub>600</sub> = 0.04) vs. sterile water | 3 h | 3 biological pools per group | RNA-seq processed TPM | Supplementary cross-tissue contrast | TPM only; descriptive leaf–root comparison |

**Note: Note:** Al, aluminum; Al-A, GSE189946; Al-B, GSE147350; WT, wild type; Col-0, Columbia-0; Col-4, Columbia-4; RNA-seq, RNA sequencing; AlCl<sub>3</sub>, aluminum chloride; Fe, iron; Cd, cadmium;

Additional datasets were used to compare Al responses with immune-elicitor and abiotic-stress responses (GSE213557 [16], GSE270950 [17], GSE87215 and GSE87216 [18], and GSE108751 [19]).

GSE142747 [20] was included only for supplementary cross-tissue comparison. Dataset characteristics, experimental comparisons, and limitations are summarized in Table 1 and Supplementary Table S1.

Cu, copper; NaCl, sodium chloride; flg22, flagellin-derived 22-amino-acid peptide; FLS2, flagellin-sensing 2; pCASP1, promoter of Casparian strip membrane domain protein 1; GFP, green fluorescent protein; DAMP, damage-associated molecular pattern; ATH1, Arabidopsis ATH1 Genome Array; GPL7299, GEO platform identifier; TPM, transcripts per million; OD₆₀₀, optical density at 600 nm; Pst, *Pseudomonas syringae* pv. tomato. Biological replication refers to the samples used in the specified comparisons. GSE213557 analyses were restricted to the Col-0 subset. GSE270950 used whole-root RNA-seq following endodermis-targeted FLS2 signaling. Additional dataset information and limitations are provided in Supplementary Table S1.

### 2.2. RNA-Seq Preprocessing, Quantification, and Quality Control

Raw sequencing data for GSE189946 and GSE147350 were retrieved from the Sequence Read Archive (SRA) using SRA Toolkit v3.4.1 (`prefetch` and `fasterq-dump`). Single-end reads were quality-filtered and adapter-trimmed using fastp v1.4.0 with default settings [21]. Transcript abundance was quantified using Salmon v2.11.0 [22] against an Ensembl Plants reference corresponding to the *Arabidopsis thaliana* TAIR10 genome assembly and Araport11 annotation [23]. The original cDNA download release was not recorded, but all 48,359 sequences and their gene assignments were verified against a reconstruction from Ensembl Plants release 63. The Salmon index contained 48,268 transcripts after removing 91 identical-sequence duplicates, 80 of which matched transcripts assigned to different loci. The index was constructed with a k-mer length of 31 without genomic decoys, and quantification used the retained transcript entries. Salmon employed selective alignment, automatic library-type detection, sequence-bias correction, and the default single-end fragment-length prior (mean 250 nucleotides; standard deviation 25 nucleotides).

Transcript estimates were summarized to gene-level counts using tximport (`type = "salmon"`, `countsFromAbundance = "no"`) after removing isoform suffixes [24]. Genes with total estimated counts ≥ 10 across all libraries within each dataset were retained, yielding 21,520 genes for GSE189946 and 22,336 for GSE147350. Principal component analysis (PCA) was performed separately for each dataset using centered, unscaled variance-stabilized expression values from DESeq2 (`blind = TRUE`) [25]. Sample assignments and quality-control metrics are provided in Supplementary Table S1, and PCA results are shown in Supplementary Figure S1.

### 2.3. Differential-Expression Analysis and Gene Eligibility

Raw sequencing data for GSE189946 and GSE147350 were retrieved from the Sequence Read Archive (SRA) using SRA Toolkit v3.4.1 (`prefetch` and `fasterq-dump`). Single-end reads were quality-filtered and adapter-trimmed using fastp v1.4.0 with default settings [21]. Transcript abundance was quantified using Salmon v2.11.0 [22] against an Ensembl Plants reference corresponding to the *Arabidopsis thaliana* TAIR10 genome assembly and Araport11 annotation [23]. The original cDNA download release was not recorded, but all 48,359 sequences and their gene assignments were verified against a reconstruction from Ensembl Plants release 63. The Salmon index contained 48,268 transcripts after removing 91 identical-sequence duplicates, 80 of which matched transcripts assigned to different loci. The index was constructed with a k-mer length of 31 without genomic decoys, and quantification used the retained transcript entries. Salmon employed selective alignment, automatic library-type detection, sequence-bias correction, and the default single-end fragment-length prior (mean 250 nucleotides; standard deviation 25 nucleotides).

Transcript estimates were summarized to gene-level counts using tximport (`type = "salmon"`, `countsFromAbundance = "no"`) after removing isoform suffixes [24]. Genes with total estimated counts ≥ 10 across all libraries within each dataset were retained, yielding 21,520 genes for GSE189946 and 22,336 for GSE147350. Principal component analysis (PCA) was performed separately for each dataset using centered, unscaled variance-stabilized expression values from DESeq2 (`blind = TRUE`) [25]. Sample assignments and quality-control metrics are provided in Supplementary Table S1, and PCA results are shown in Supplementary Figure S1.

### 2.4. Gene Ontology Analysis and Immune-Related Gene Catalogs

Gene Ontology (GO) biological process (BP) enrichment analysis used *Arabidopsis thaliana* annotations (ARATH-mod.gaf.gz; 4 August 2026) and the GO basic ontology (26 July 2026) [27,28]. Annotations were propagated through `is_a` and `part_of` relationships, excluding NOT-qualified annotations and ND evidence codes. Significantly upregulated and downregulated genes in Al-A were analyzed separately against a background of 14,697 genes with valid adjusted *P* values, positive expression estimates, and GO BP annotations, including 3,671 upregulated and 3,385 downregulated genes. Terms containing 10–3,000 background genes were evaluated using one-sided hypergeometric tests, with BH correction across 2,208 eligible terms per analysis. Sensitivity analyses additionally applied an absolute LFC threshold of 1 (Supplementary Table S3).

A GO-based catalog of defense- and immune-associated genes was constructed independently of the Al differential-expression results and fixed before enrichment and cross-experiment analyses. The core catalog comprised 1,418 genes annotated to defense response (GO:0006952), immune response (GO:0006955), immune system process (GO:0002376), or innate immune response (GO:0045087). An additional 1,288 genes belonged to broader stress- and signaling-related categories, while two genes were contributed by a literature-informed 51-gene panel, yielding a combined catalog of 2,708 genes.

This GO-derived core catalog was distinct from the literature-defined core immunity response (CIR) gene set examined in Section 2.6. Functional categories, annotation evidence, and immune-module analyses are provided in Supplementary Table S3 and Supplementary Data S1.

### 2.5. Immune-Gene Enrichment and Cross-Experiment Concordance

Immune-gene enrichment was assessed separately for Al-A and Al-B using two-sided Fisher’s exact tests (`stats::fisher.test`; R v4.5.3). Members of the predefined immune catalog or functional modules were compared with nonmembers using the statistical backgrounds defined in Section 2.3 (21,516 and 22,336 genes). Associations were summarized using conditional maximum-likelihood odds ratios (ORs) and exact 95% confidence intervals (CIs). Expression-stratified analyses used exact conditional tests (`stats::mantelhaen.test`, `exact = TRUE`) based on DESeq2 `baseMean` expression ranks, with ten strata for single-dataset analyses and a 5 × 5 grid of study-specific expression ranks (24 occupied strata) for cross-dataset analyses. Tied values were ranked by original gene order, and strata with zero row or column margins were excluded.

Sensitivity analyses evaluated four approaches: the primary gene universe, restriction to genes with valid original adjusted *P* values, BH re-adjustment across all finite raw *P* values, and exclusion of *MYC2* (AT1G32640), which had ambiguous locus-specific quantification. Additional analyses excluded hypoxia-associated genes (complete GO-annotated set), oxidative-stress-associated genes (predefined functional module), or both from the core immune module and corresponding reference universe, retaining the original differential-expression estimates and classifications. Ten differential-expression endpoints and 14 functional modules were evaluated across the four approaches using Fisher’s exact and expression-stratified tests (1,120 tests), with BH correction across the complete test family.

Two terpene synthase loci (AT3G25820 and AT3G25830) shared an identical reference transcript sequence. Salmon retained AT3G25830.1, while three other AT3G25820 isoforms remained in the index. Additional sensitivity analyses excluded both loci, alone or together with *MYC2*, from the gene catalogs and statistical backgrounds. Enrichment and directional concordance were reassessed using the original procedures, with separate BH corrections across three additional test families: 16 single-dataset enrichment tests, 16 jointly tested outcome tests, and two directional concordance tests.

Cross-experiment directional concordance was evaluated among 5,621 genes significantly differentially expressed in both Al datasets, with agreement defined by matching signs of fitted LFCs. Two-sided Fisher’s exact tests compared concordance between immune-catalog members and nonmembers, using the complete jointly significant gene set as the background for all 14 functional module comparisons.

BH correction was applied across these 14 tests. Complete contingency tables, effect estimates, confidence intervals, and sensitivity results are provided in Supplementary Table S3.

### 2.6. Elicitor-Response Gene Sets and CIR Comparisons

Al-responsive transcription was compared with gene sets published by Bjornson et al. [7], comprising 970 common elicitor-upregulated genes and 38 identifiable CIR genes, with 37 genes shared between the sets. Although the original study reported 39 CIR genes, only 38 identifiable Arabidopsis Genome Initiative (AGI) loci were listed in its Supplementary Table 6.

Genes were classified into three mutually exclusive categories: CIR genes, common elicitor-upregulated genes excluding CIR members, and all remaining genes. Eligible genes required canonical nuclear or organellar AGI identifiers and finite raw *P* values, adjusted *P* values, and LFCs. *MYC2* was excluded because of ambiguous locus-specific quantification associated with AT1G32630. The resulting backgrounds comprised 21,515 genes for Al-A and 21,468 for Al-B, including 32 and 33 eligible CIR genes, respectively.

Significant upregulation was defined as adjusted *P* < 0.05 and LFC > 0. CIR enrichment was compared with all non-CIR genes and with common elicitor-upregulated genes excluding CIR members using one-sided Fisher’s exact tests, conditional maximum-likelihood ORs, and two-sided exact 95% CIs.

Additional analyses used expression-matched non-CIR controls selected by greedy nearest-neighbor matching without replacement, based on log₂(DESeq2 `baseMean` + 1), with a caliper of 0.5. CIR genes were processed in ascending expression order, with AGI-based tie-breaking. Nuclear and organellar genes were eligible as controls, yielding 32 matched pairs for Al-A and 33 for Al-B. In Al-A, *GLR2.9* (AT2G29100) was matched to the chloroplast gene ATCG00540. Matched comparisons used one-sided exact binomial tests of discordant pairs (equivalent to exact McNemar tests), with matched ORs and exact CIs derived from discordant-pair counts.

Sensitivity analyses additionally applied an LFC threshold of ≥ 1. The 12 comparisons (two datasets × two thresholds × three reference comparisons) were adjusted together using the BH procedure. Holm adjustment and leave-one-CIR-out analyses were also performed, removing each CIR gene and its original matched control, where applicable, without rematching. Gene-level responses, reference membership, matched pairs, and complete statistical results are provided in Supplementary Table S4.

### 2.7. Cross-Stress Transcriptomic Comparisons

Fitted LFCs from Al-A and Al-B were compared with 18 external root transcriptomic contrasts and one supplementary leaf pathogen-response contrast (Table 1). Root comparisons included 11 immune-elicitor contrasts, three low-differential-expression *fls2* reference contrasts, one independent Al comparison, and cadmium, copper, and sodium chloride treatments. GSE112960 was excluded because none of eight examined pattern-triggered immunity (PTI) markers showed significant induction, and sequencing runs were confounded with treatment in two flg22 contrasts.

For GSE213557 and GSE270950, LFCs were estimated from deposited counts using DESeq2 v1.50.2 (R v4.5.3), with median-ratio normalization and a minimum of 10 counts in at least three libraries.

GSE213557 used an iron-by-flg22 model to estimate treatment effects within each iron condition, whereas GSE270950 used separate genotype-by-treatment models at each time point. GSE87215 and GSE87216 were jointly normalized using robust multi-array average (RMA) [29] with affy v1.88.0 [30]. Uniquely mapped probes (ath1121501.db v3.13.0) were averaged within genes, and treatment effects were estimated using limma v3.66.0 [31] (R v4.5.2). For GSE108751, deposited LOWESS-normalized log₂ stress/control ratios were summarized using the median across uniquely mapped probes and averaged across three arrays per treatment. For GSE142747, three verified profiles per group were used, retaining genes with TPM ≥ 1 in at least three profiles in either group. D36E treatment effects were estimated using limma-trend on log₂(TPM + 1) values.

Gene identifiers were harmonized to canonical AGI loci, excluding *MYC2*, and finite expression-effect estimates and raw *P* values, where available, were required. Common gene sets of 8,170 genes for Al-A and 8,176 for Al-B were retained across all 19 comparisons, with effects oriented as treatment relative to control. Transcriptional similarities were evaluated using Spearman and Pearson correlations, directional agreement, expected agreement based on marginal sign frequencies, excess and balanced agreement, and the phi coefficient. Directional comparisons excluded zero effects and were repeated for genes with absolute effects ≥ 0.5 in both contrasts. Sensitivity analyses considered genes with Al-dataset `baseMean` ≥ 50, Al-associated absolute LFCs ≥ 1, and exclusion of selected oxidative-stress and hypoxia annotations.

Descriptive uncertainty was assessed for 15 contrasts with separate treatment and control expression profiles. Three complete expression profiles per group were independently resampled with replacement across 299 iterations (seed 20261117). Resampling used log₂(DESeq2-normalized counts + 0.5) for GSE213557 and GSE270950, gene-level log₂ RMA expression for GSE87215 and GSE87216, and log₂(TPM + 1) for GSE142747, with normalization unchanged. Resampled treatment–control differences were correlated with fixed Al-associated effects using Spearman correlation, and empirical 2.5th and 97.5th percentiles provided descriptive intervals. The four GSE108751 contrasts were excluded from resampling because they relied on deposited treatment/control ratios. Cross-stress correlations were interpreted descriptively because of differences in experimental conditions, tissue composition, genetic backgrounds, measurement platforms, and shared controls. Complete results and sensitivity analyses are provided in Supplementary Table S5 and Supplementary Figure S3.

### 2.8. Rapid Stress Response Element (RSRE) Motif Analysis

Fitted LFCs from Al-A and Al-B were compared with 18 external root transcriptomic contrasts and one supplementary leaf pathogen-response contrast (Table 1). Root comparisons included 11 immune-elicitor contrasts, three low-differential-expression *fls2* reference contrasts, one independent Al comparison, and cadmium, copper, and sodium chloride treatments. GSE112960 was excluded because none of eight examined pattern-triggered immunity (PTI) markers showed significant induction, and sequencing runs were confounded with treatment in two flg22 contrasts.

For GSE213557 and GSE270950, LFCs were estimated from deposited counts using DESeq2 v1.50.2 (R v4.5.3), with median-ratio normalization and a minimum of 10 counts in at least three libraries.

GSE213557 used an iron-by-flg22 model to estimate treatment effects within each iron condition, whereas GSE270950 used separate genotype-by-treatment models at each time point. GSE87215 and GSE87216 were jointly normalized using robust multi-array average (RMA) [29] with affy v1.88.0 [30]. Uniquely mapped probes (ath1121501.db v3.13.0) were averaged within genes, and treatment effects were estimated using limma v3.66.0 [31] (R v4.5.2). For GSE108751, deposited LOWESS-normalized log₂ stress/control ratios were summarized using the median across uniquely mapped probes and averaged across three arrays per treatment. For GSE142747, three verified profiles per group were used, retaining genes with TPM ≥ 1 in at least three profiles in either group. D36E treatment effects were estimated using limma-trend on log₂(TPM + 1) values.

Gene identifiers were harmonized to canonical AGI loci, excluding *MYC2*, and finite expression-effect estimates and raw *P* values, where available, were required. Common gene sets of 8,170 genes for Al-A and 8,176 for Al-B were retained across all 19 comparisons, with effects oriented as treatment relative to control. Transcriptional similarities were evaluated using Spearman and Pearson correlations, directional agreement, expected agreement based on marginal sign frequencies, excess and balanced agreement, and the phi coefficient. Directional comparisons excluded zero effects and were repeated for genes with absolute effects ≥ 0.5 in both contrasts. Sensitivity analyses considered genes with Al-dataset `baseMean` ≥ 50, Al-associated absolute LFCs ≥ 1, and exclusion of selected oxidative-stress and hypoxia annotations.

Descriptive uncertainty was assessed for 15 contrasts with separate treatment and control expression profiles. Three complete expression profiles per group were independently resampled with replacement across 299 iterations (seed 20261117). Resampling used log₂(DESeq2-normalized counts + 0.5) for GSE213557 and GSE270950, gene-level log₂ RMA expression for GSE87215 and GSE87216, and log₂(TPM + 1) for GSE142747, with normalization unchanged. Resampled treatment–control differences were correlated with fixed Al-associated effects using Spearman correlation, and empirical 2.5th and 97.5th percentiles provided descriptive intervals. The four GSE108751 contrasts were excluded from resampling because they relied on deposited treatment/control ratios. Cross-stress correlations were interpreted descriptively because of differences in experimental conditions, tissue composition, genetic backgrounds, measurement platforms, and shared controls. Complete results and sensitivity analyses are provided in Supplementary Table S5 and Supplementary Figure S3.

### 2.9. Software Used

Computational analyses were performed using R and Python, with software versions and analytical procedures described in Sections 2.2–2.8. Gene Ontology annotation processing and RSRE motif identification were implemented in Python. Figures were generated using Matplotlib v3.11.2 [33] and assembled and formatted using Inkscape v1.4.3.

## 3. Results

### 3.1. Aluminum Exposure Induces Extensive Transcriptional Changes in *Arabidopsi*s Roots

Genome-wide analysis revealed extensive transcriptional responses to aluminum exposure in both datasets (Figure 1). In Al-A (GSE189946; 25 µM AlCl₃, 3 h), 9,849 of 21,516 eligible genes (45.8%) were differentially expressed (adjusted *P* < 0.05), including 5,178 upregulated (24.1%) and 4,671 downregulated (21.7%) genes. In Al-B (GSE147350; 10 µM AlCl₃, 6 h), 9,591 of 21,469 genes (44.7%) were differentially expressed, including 4,776 upregulated (22.2%) and 4,815 downregulated (22.4%) genes (Figure 1A,B). No minimum fold-change threshold was applied. Introducing an absolute log₂ fold-change threshold of ≥ 2 reduced the differentially expressed genes to 1,027 in Al-A and 1,449 in Al-B (Supplementary Table S2).

**Figure 1.**
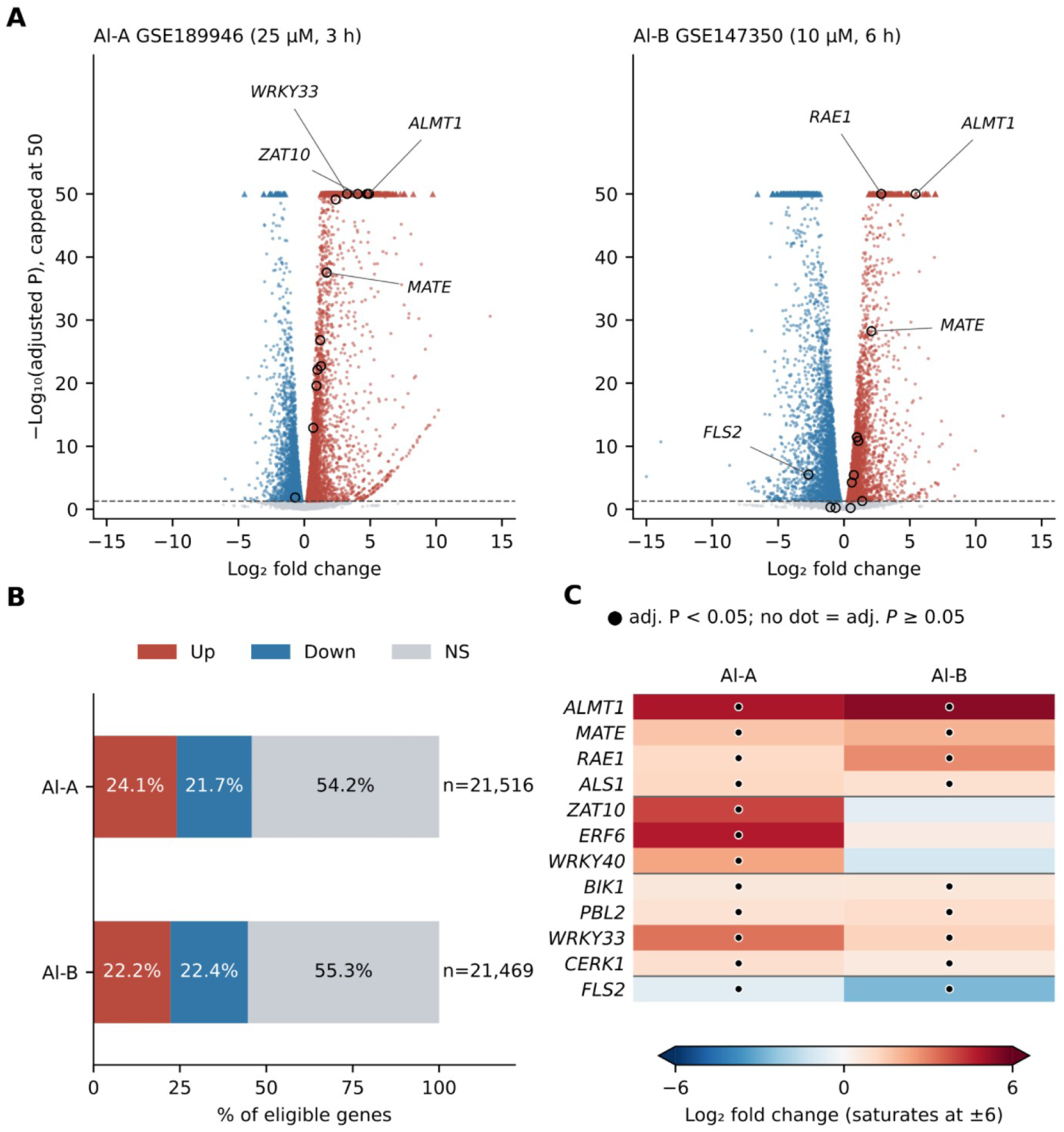
Genome-wide transcriptional responses to aluminum exposure in *Arabidopsis thaliana* roots. **(A)** Volcano plots showing unshrunken DESeq2 log₂ fold changes and −log₁₀(Benjamini–Hochberg-adjusted *P* values) for Al-A and Al-B. Red, blue, and gray indicate significantly upregulated, downregulated, and nonsignificant genes, respectively. The dashed line indicates adjusted *P* = 0.05. The vertical scale is capped at 50, with triangles indicating clipped values; log₂ fold changes are displayed within ±15. Open circles identify the 12 representative genes. **(B)** Proportions of upregulated, downregulated, and nonsignificant genes among 21,516 eligible genes in Al-A and 21,469 in Al-B. **(C)** Expression responses of 12 representative genes associated with aluminum handling, stress regulation, and immune signaling. Colors indicate unshrunken log₂ fold changes (scale capped at ±6), and circular markers indicate adjusted *P* < 0.05. Gene identifiers and differential-expression statistics are provided in Supplementary Table S2.

We examined 12 representative genes associated with aluminum responses, stress regulation, and immune-related functions (Figure 1C; Supplementary Table S2). Four aluminum-associated genes (*ALMT1*, *AtMATE*, *RAE1*, and *ALS1*) and four immune-associated genes (*BIK1*, *PBL2*, *WRKY33*, and *CERK1*) were significantly upregulated in both datasets, whereas *FLS2* was significantly downregulated. In contrast, *ZAT10*, *ERF6*, and *WRKY40* were significantly upregulated only in Al-A. These findings identify shared transcriptional responses among several aluminum- and immune-associated genes across the two experimental conditions.

### 3.2. Aluminum Exposure Preferentially Upregulates Stress- and Defense-Associated Genes

Gene Ontology (GO) biological-process enrichment analysis of Al-A upregulated genes identified prominent hypoxia- and defense-related responses (Figure 2A; Supplementary Table S3). Of 5,178 upregulated genes, 3,671 had GO biological-process annotations within the eligible background of 14,697 genes. Among these, 169 were associated with cellular response to hypoxia (2.90-fold enrichment; BH-adjusted *P* = 7.39 × 10⁻⁵⁰), and 508 with defense response (1.78-fold; adjusted *P* = 4.22 × 10⁻⁴⁸). Other enriched terms included response to oxidative stress (181 genes; 1.62-fold; adjusted *P* = 1.14 × 10⁻¹¹), response to water deprivation (161 genes; 1.55-fold; adjusted *P* = 1.58 × 10⁻⁸), and flavonoid biosynthetic process (26 genes; 2.08-fold; adjusted *P* = 7.69 × 10⁻⁴). GO enrichment was performed for Al-A only.

**Figure 2.**
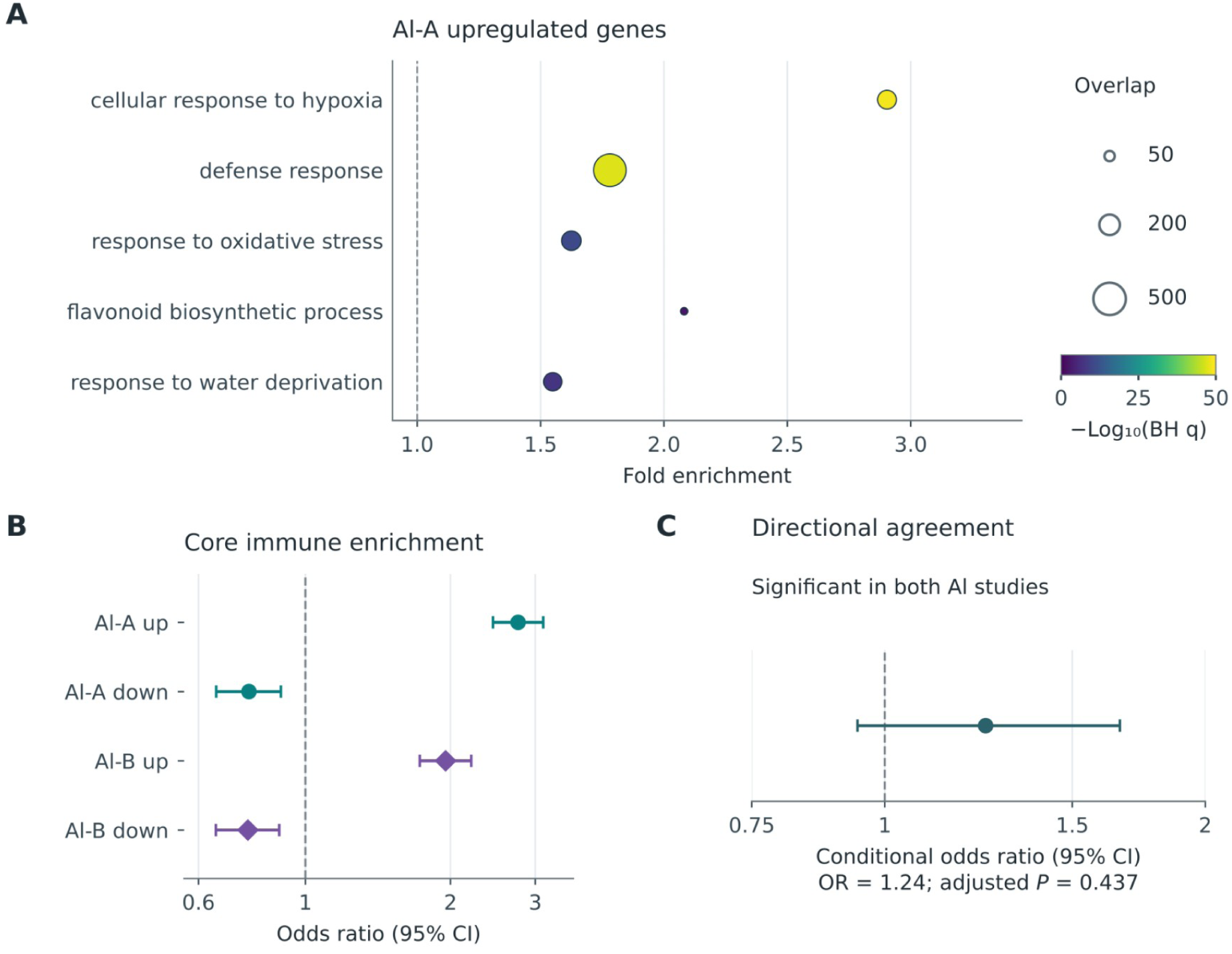
Functional enrichment and directional concordance of aluminum-responsive genes in *Arabidopsis thaliana*. **(A)** Selected Gene Ontology (GO) biological-process terms enriched among upregulated genes in Al-A (GSE189946). Enrichment was assessed using one-sided hypergeometric tests with Benjamini–Hochberg (BH) correction across 2,208 terms, using 3,671 annotated upregulated genes and a background of 14,697 GO-annotated genes. Marker size represents overlapping gene counts, and color indicates −log₁₀(BH-adjusted *P*), capped at 50. **(B)** Enrichment of core defense/immune catalog genes among significantly upregulated and downregulated genes in Al-A and Al-B (GSE147350). Conditional odds ratios and exact 95% confidence intervals were calculated using two-sided Fisher’s exact tests, with backgrounds of 21,516 and 22,336 genes, respectively. **(C)** Directional concordance of core defense/immune catalog genes compared with other genes significantly differentially expressed in both datasets. The point and whiskers represent the conditional odds ratio and exact 95% confidence interval, respectively (BH-adjusted *P* = 0.437). Dashed vertical lines indicate the reference value of 1. Odds-ratio axes in panels B and C are logarithmic. Complete results are provided in Supplementary Table S3.

We next examined the predefined 1,418-gene core defense/immune catalog, distinct from the literature-derived core immunity response (CIR) gene set examined in Section 3.3. Of these genes, 1,205 and 1,270 were eligible for enrichment analysis in Al-A and Al-B, respectively. Core defense/immune genes were significantly enriched among upregulated genes in both datasets (Figure 2B), with greater enrichment in Al-A (odds ratio [OR] = 2.76; 95% confidence interval [CI] = 2.45–3.12; global BH-adjusted *P* = 9.47 × 10⁻⁵⁸) than in Al-B (OR = 1.95; 95% CI = 1.73–2.21; adjusted *P* = 1.50 × 10⁻²⁴).

Conversely, these genes were underrepresented among downregulated genes in both datasets (Al-A: OR = 0.76, 95% CI = 0.65–0.89, adjusted *P* = 9.50 × 10⁻⁴; Al-B: OR = 0.76, 95% CI = 0.65–0.88, adjusted *P* = 5.26 × 10⁻⁴). Enrichment backgrounds comprised 21,516 genes for Al-A and 22,336 for Al-B, including 867 Al-B genes without adjusted *P* values following independent filtering.

Upregulated core defense/immune genes remained enriched after expression stratification (OR = 2.65, 95% CI = 2.34–3.00 for Al-A; OR = 1.86, 95% CI = 1.63–2.12 for Al-B). Enrichment also persisted after excluding genes associated with hypoxia and oxidative stress from the catalog and corresponding reference backgrounds (Al-A: OR = 2.54, 95% CI = 2.24–2.88; Al-B: OR = 1.91, 95% CI = 1.68–2.18; Supplementary Table S3).

Additional sensitivity analyses excluding AT3G25820 and AT3G25830, alone or together with *MYC2*, produced consistent results. Core defense/immune genes remained enriched among upregulated genes and underrepresented among downregulated genes in both datasets. All 16 single-dataset enrichment tests remained significant after BH correction (adjusted *P* ≤ 4.75 × 10⁻⁴). Across all 34 additional tests, the maximum relative change in ORs was 0.40%, with no changes in statistical significance classifications (Supplementary Table S3).

Directional concordance was examined among 5,621 genes significantly differentially expressed in both Al datasets (Figure 2C). Of these, 4,703 (83.7%) showed concordant expression directions, including 401 of 465 core defense/immune genes (86.2%) and 4,302 of 5,156 other genes (83.4%). This difference was not statistically significant (OR = 1.24; 95% CI = 0.94–1.66; Fisher’s exact *P* = 0.132; BH-adjusted *P* = 0.437). Directional concordance results remained unchanged following the additional locus-exclusion sensitivity analyses (Supplementary Table S3).

### 3.3. Transcriptional Responses of Elicitor-Responsive Genes to Aluminum Exposure

We compared aluminum-responsive transcription with the common elicitor-upregulated and core immunity response (CIR) gene sets published by Bjornson et al. [7] (Figure 3A; Supplementary Table S4). The reference sets comprised 970 commonly upregulated genes and 38 identifiable CIR genes, with 37 genes shared between them. The eligible backgrounds included 21,515 genes in Al-A and 21,468 in Al-B. Among genes outside both reference sets, 4,419 of 20,609 (21.4%) were significantly upregulated in Al-A and 4,382 of 20,557 (21.3%) in Al-B. In contrast, common elicitor-upregulated genes excluding CIR members showed substantially higher upregulation frequencies (Al-A: 740/874, 84.7%; Al-B: 384/878, 43.7%). Among eligible CIR genes, 19 of 32 (59.4%) were upregulated in Al-A and 10 of 33 (30.3%) in Al-B. These results indicate considerable overlap between aluminum-responsive and established elicitor-responsive transcription, particularly in Al-A.

**Figure 3.**
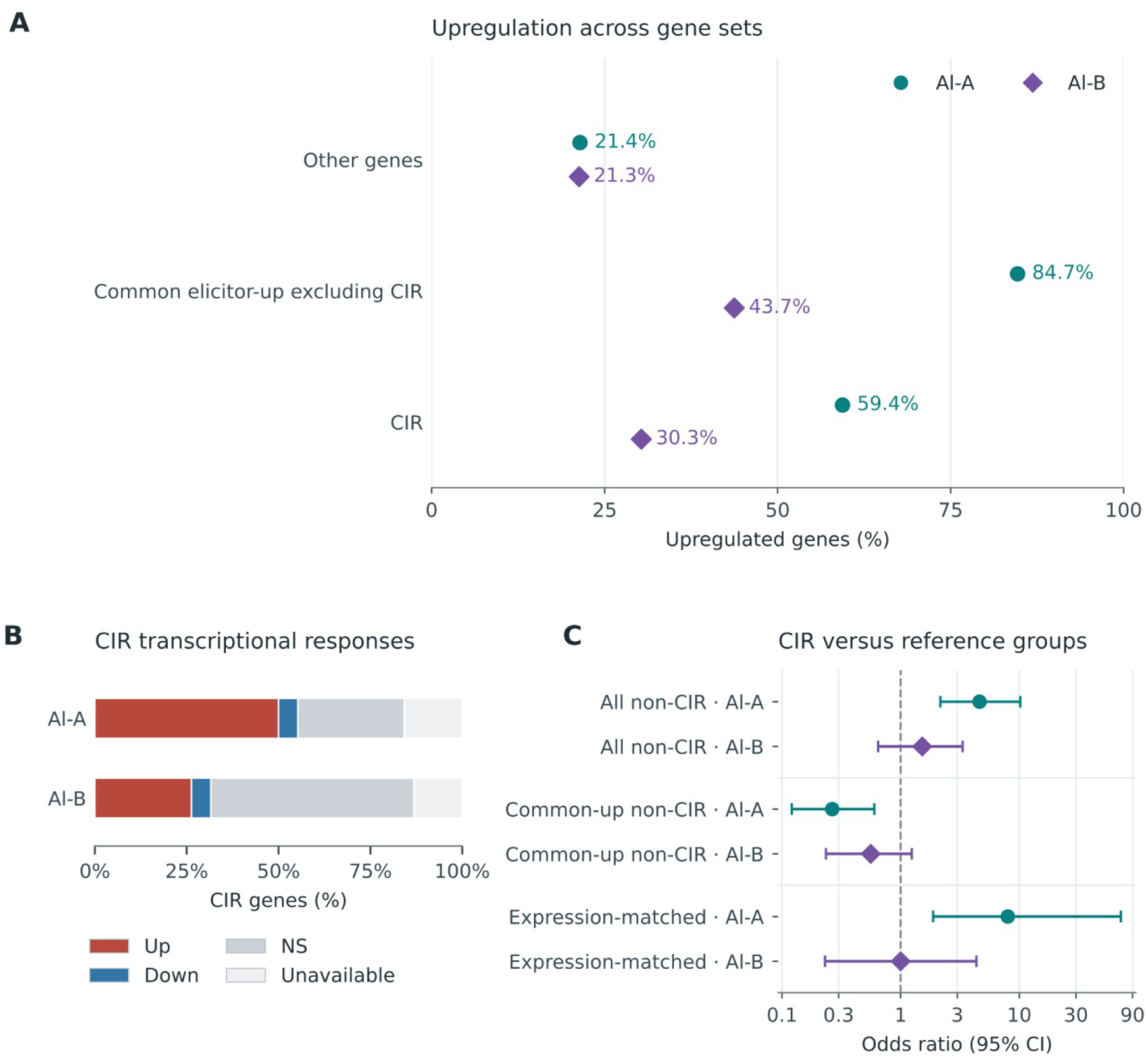
Transcriptional responses of elicitor-responsive and core immunity response genes to aluminum exposure. **(A)** Proportions of significantly upregulated genes across three mutually exclusive categories: other genes, common elicitor-upregulated genes excluding core immunity response (CIR) members, and CIR genes. Reference sets were obtained from Bjornson et al. [7]. Teal circles and purple diamonds represent Al-A (GSE189946) and Al-B (GSE147350), respectively. Upregulation was defined as adjusted *P* < 0.05 and positive log₂ fold change. **(B)** Differential-expression classifications of the 38 CIR genes in both datasets. Red, blue, gray, and light gray indicate upregulated, downregulated, nonsignificant, and unavailable genes, respectively. Individual gene responses are shown in Supplementary Figure S2. **(C)** Odds ratios for CIR upregulation relative to all eligible non-CIR genes, common elicitor-upregulated genes excluding CIR members, and expression-matched non-CIR controls. Unmatched comparisons used Fisher’s exact tests, while matched comparisons used discordant pairs following one-to-one expression matching. Points and whiskers represent odds ratios and exact 95% confidence intervals. One-sided enrichment tests were BH-adjusted across 12 comparisons. The dashed vertical line indicates an odds ratio of 1, and the horizontal axis is logarithmic. Complete results are provided in Supplementary Table S4.

Of the 38 CIR genes, Al-A showed 19 upregulated, two downregulated, 11 nonsignificant, and six unavailable genes. The corresponding counts for Al-B were 10, two, 21, and five, respectively (Figure 3B; Supplementary Figure S2). Nine CIR genes were significantly upregulated in both datasets, while *ILL3* was significantly downregulated in both. No CIR gene showed significant changes in opposite directions.

CIR enrichment depended on the reference group (Figure 3C). Compared with all eligible non-CIR genes, CIR genes showed significantly greater odds of upregulation in Al-A (odds ratio [OR] = 4.62; 95% confidence interval [CI] = 2.16–10.20; BH-adjusted *P* = 1.26 × 10⁻⁴), but not in Al-B (OR = 1.52; 95% CI = 0.65–3.32; adjusted *P* = 0.362). Expression-matched comparisons similarly supported enrichment in Al-A (OR = 8.00; 95% CI = 1.88–71.72; adjusted *P* = 0.00262), but not Al-B (OR = 1.00; 95% CI = 0.23–4.35; adjusted *P* = 0.935). However, CIR genes showed numerically lower odds of upregulation than common elicitor-upregulated genes excluding CIR members (Al-A: OR = 0.27, 95% CI = 0.12–0.60; Al-B: OR = 0.56, 95% CI = 0.23–1.24). One-sided enrichment tests did not support preferential CIR upregulation relative to this group (both BH-adjusted *P* = 0.9998). All enrichment tests used the one-sided alternative of greater CIR upregulation, with two-sided 95% CIs.

Applying an additional log₂ fold-change threshold of ≥ 1 strengthened the association between CIR membership and upregulation relative to all non-CIR genes in Al-A (OR = 7.13; 95% CI = 3.23–15.23; BH-adjusted *P* = 1.55 × 10⁻⁵) and Al-B (OR = 3.23; 95% CI = 1.18–7.65; adjusted *P* = 0.0278).

However, the Al-B association was not significant after Holm correction (*P* = 0.0928) or expression matching (OR = 2.50; 95% CI = 0.41–26.25; adjusted *P* = 0.388). In contrast, the expression-matched association remained significant in Al-A (OR = 12.00; 95% CI = 1.78–512.97; adjusted *P* = 0.00513), although the confidence interval was wide. Overall, CIR-associated enrichment was more consistently supported in Al-A than in Al-B.

### 3.4. Cross-Stress Transcriptional Similarities and RSRE Motif Enrichment in Aluminum-Responsive Genes

We compared aluminum-associated transcriptional responses with publicly available datasets representing immune elicitors, abiotic stresses, and low-differential-expression reference conditions (Figure 4A; Supplementary Table S5). Using common gene sets of 8,170 genes for Al-A and 8,176 for Al-B, Spearman correlations across 18 root contrasts ranged from −0.173 to 0.392 for Al-A and from −0.078 to 0.483 for Al-B. The CASP comparisons represented flg22 responses in roots expressing FLS2 under the endodermis-specific CASP1 promoter in an *fls2* mutant background. Among elicitor comparisons, Al-A showed its highest correlation with the 30-minute CASP flg22 response (ρ = 0.377), whereas Al-B showed its highest correlation with the 480-minute response (ρ = 0.483). The independent aluminum comparison yielded correlations of 0.357 and 0.448 for Al-A and Al-B, respectively. Al-A also showed transcriptional similarity with cadmium exposure (ρ = 0.392), comparable to its correlation with the independent aluminum treatment.

**Figure 4.**
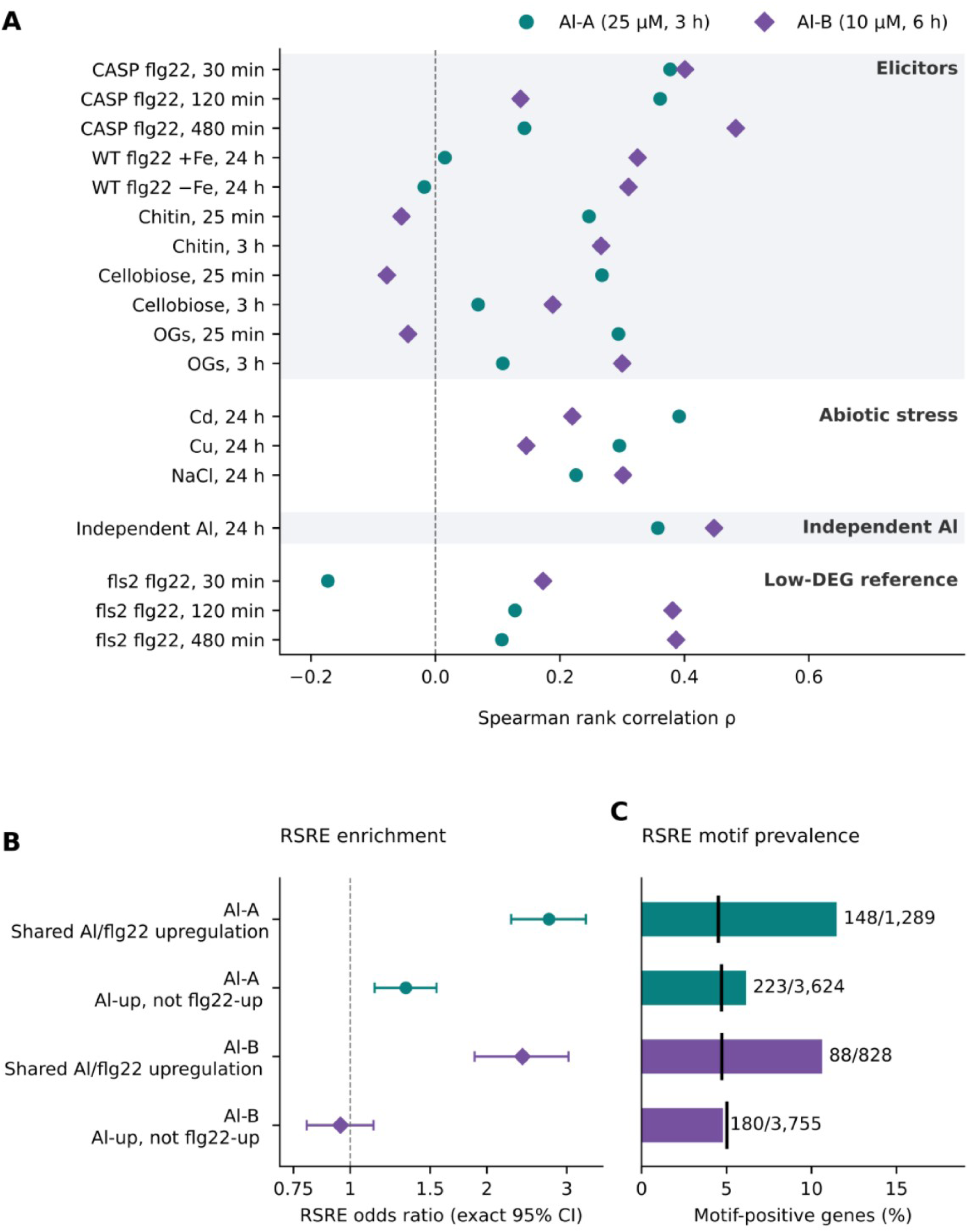
Cross-stress transcriptional correlations and RSRE motif enrichment in aluminum-responsive *Arabidopsis* genes. **(A)** Spearman correlations between aluminum-associated transcriptional responses and 18 external root contrasts representing immune elicitors, abiotic stresses, an independent aluminum treatment, and low-differential-expression reference conditions. Correlations were calculated using common gene sets of 8,170 genes for Al-A (GSE189946) and 8,176 for Al-B (GSE147350). Teal circles and purple diamonds represent Al-A and Al-B, respectively. CASP denotes endodermis-restricted FLS2 expression in an *fls2* background; OGs denotes oligogalacturonides, and chitin treatments used chito-oligomers. Additional comparisons and sensitivity analyses are provided in Supplementary Figure S3 and Supplementary Table S5. **(B)** RSRE enrichment among genes jointly upregulated by aluminum and 30-minute CASP flg22 treatment, and genes upregulated by aluminum but not significantly upregulated by flg22. Each subset was compared with its complement within a common background of 19,566 genes. Points and whiskers represent conditional odds ratios and exact 95% confidence intervals from two-sided Fisher’s exact tests, with Benjamini–Hochberg correction across four comparisons. The dashed vertical line indicates an odds ratio of 1. **(C)** Percentage of RSRE-containing genes in the four subsets shown in panel B. Black vertical ticks indicate motif prevalence in the corresponding background complements. RSRE motifs (CGCGTT or AACGCG) were identified by exact sequence matching within strand-specific upstream regions extending up to 500 bp from gene boundaries. Complete results are provided in Supplementary Table S6.

Several *fls2* reference contrasts with relatively few differentially expressed genes also showed appreciable correlations, particularly in Al-B (ρ = 0.381 and 0.387 at 120 and 480 minutes, respectively). A supplementary comparison with the leaf response to *Pseudomonas syringae* pv. *tomato* D36E (GSE142747) yielded correlations of 0.481 for Al-A and 0.234 for Al-B. Overall, transcriptional similarities varied across immune-elicitor and abiotic-stress conditions. Additional sensitivity analyses and descriptive profile-resampling intervals for 15 comparator contrasts are provided in Supplementary Table S5 and Supplementary Figure S3.

We next examined the rapid stress response element (RSRE; CGCGTT or its reverse complement AACGCG) among genes responding to aluminum and the 30-minute CASP flg22 treatment (Figure 4B,C; Supplementary Table S6). The common background comprised 19,566 genes, including 974 containing an RSRE motif. Among genes jointly upregulated by Al-A and flg22, 148 of 1,289 (11.5%) contained RSRE, compared with 826 of 18,277 (4.5%) in the complement (odds ratio [OR] = 2.74; 95% confidence interval [CI] = 2.26–3.30; BH-adjusted *P* = 1.11 × 10⁻²¹). Similar enrichment was observed for Al-B (88/828, 10.6%, versus 886/18,738, 4.7%; OR = 2.40; 95% CI = 1.88–3.03; adjusted *P* = 2.81 × 10⁻¹¹).

Among aluminum-upregulated genes not significantly upregulated by flg22, RSRE enrichment was weaker in Al-A (223/3,624, 6.2%; OR = 1.33; 95% CI = 1.13–1.55; adjusted *P* = 5.84 × 10⁻⁴) and absent in Al-B (180/3,755, 4.8%; OR = 0.95; 95% CI = 0.80–1.13; adjusted *P* = 0.588). Each group was compared with its respective complement within the common background. Expression-stratified analyses yielded similar ORs of 2.74 and 2.38 for jointly upregulated genes in Al-A and Al-B, compared with 1.33 and 0.94 for genes upregulated by aluminum but not significantly by flg22 (Supplementary Table S6).

RSRE was also present in 168 of 1,501 flg22-upregulated genes (11.2%). Among flg22-upregulated genes that did not meet the corresponding aluminum-upregulation criterion, motif prevalence was 20/212 (9.4%) for Al-A and 80/673 (11.9%) for Al-B. Thus, RSRE occurrence was not restricted to genes jointly upregulated by aluminum and flg22.

## 4. Discussion

Our genome-wide analysis revealed an immune-response-like transcriptional program in aluminum-exposed *Arabidopsis* roots, characterized by preferential upregulation of defense- and immune-associated genes across two experimental conditions. Previous studies have largely focused on aluminum toxicity, tolerance, and detoxification, although connections with plant–microorganism interactions have been reported. For example, *ALMT1*, which mediates aluminum-activated malate efflux [2], is transcriptionally responsive to the bacterial elicitor flg22 [10], and *ALMT1*-dependent malate secretion contributes to the recruitment of beneficial rhizobacteria [34,35]. Increased expression of pathogen defense-associated genes has also been observed following prolonged exposure to ionic aluminum [14]. Our findings extend these observations through genome-wide comparisons of aluminum-responsive transcription with established immune-elicitor responses.

Plants respond to environmental challenges through both shared and stress-specific transcriptional programs. The prominent enrichment of hypoxia-associated genes in Al-A is consistent with the importance of hypoxia-related transcription in plant stress acclimation [5]. Enrichment of oxidative stress, water deprivation, and flavonoid biosynthesis annotations further illustrates the diversity of aluminum-responsive transcription. Previous studies have identified overlapping responses to biotic and abiotic stresses [9], including oxidative stress, cell wall remodeling, and metabolic changes following aluminum exposure [11]. Shared and stress-specific transcriptional responses to aluminum, low pH, iron excess, and phosphate limitation have also been reported [12]. In our study, defense/immune gene enrichment persisted after excluding selected hypoxia- and oxidative-stress-associated annotations, accounting for expression abundance, and excluding genes with ambiguous locus-specific quantification. Substantial directional agreement was also observed between the two aluminum experiments, although concordance was not significantly greater among core defense/immune genes than among other genes. Together, the GO enrichment and GO-derived catalog analyses [27,28] support preferential upregulation of defense- and immune-associated genes within the broader aluminum stress response.

To better characterize this enrichment, we examined established immune-elicitor-responsive gene sets. Bjornson et al. [7] demonstrated that early responses to diverse immune elicitors include a substantial general stress response (GSR) component and a smaller core immunity response (CIR). Although shared transcriptional responses to biotic and abiotic stresses are well documented [9], aluminum was not included among the abiotic stresses examined in that study [7]. Transcriptomic responses to aluminum and flg22 have also been investigated in grapevine leaves, primarily in relation to alternative splicing [15]. Here, the substantial representation of common elicitor-upregulated genes in both aluminum experiments complements our GO-based findings and demonstrates transcriptional overlap between aluminum stress and immune-elicitor responses in *Arabidopsis* roots.

Importantly, the broader elicitor-responsive gene set and the narrower CIR set showed different patterns. Although CIR-associated enrichment varied between aluminum experiments, common elicitor-upregulated genes were strongly represented in both. CIR genes were not preferentially upregulated relative to other common elicitor-responsive genes. These findings suggest that the transcriptional overlap involves a broad stress-responsive program rather than selective enrichment of the narrower CIR signature. The common elicitor-responsive genes may include GSR components, although their correspondence with a formally defined GSR catalog requires further investigation.

Distinguishing these gene categories provides a more informative characterization of aluminum-associated transcription than functional annotation alone.

Comparisons with additional transcriptomic datasets [16–20] revealed varying degrees of similarity between aluminum responses and those induced by cadmium, flg22, and bacterial exposure.

Appreciable correlations with some *fls2* reference contrasts further indicated that these similarities were not confined to conditions with pronounced flg22-responsive differential expression. These observations highlight shared transcriptional features across distinct environmental challenges and suggest that interactions between aluminum stress and subsequent biotic or abiotic responses warrant further investigation.

The rapid stress response element (RSRE) provided an additional perspective on genes responding to both aluminum and flg22. This motif was originally associated with rapid transcriptional responses to biotic and abiotic stresses [32]. Subsequent studies demonstrated RSRE-dependent reporter activation by flg22 and oligogalacturonides and identified calmodulin-binding transcription activator (CAMTA) proteins, including CAMTA3, as regulators of this response [36]. RSRE enrichment among genes jointly upregulated by aluminum and flg22 is consistent with its established role in stress-associated transcription. However, its occurrence among other flg22-responsive genes indicates that the motif association is not restricted to the shared aluminum–flg22 response. These findings provide a rationale for investigating RSRE-associated regulation during aluminum exposure.

Several limitations should be acknowledged. The two aluminum experiments differed in exposure conditions, root sampling, and experimental design, with relatively small biological replicate numbers and related research-group origins. Although immune-associated enrichment was observed in both datasets, the GO-derived catalog overlapped with broader stress-response annotations, and GO enrichment analysis was performed for Al-A only. External transcriptomic comparisons also involved differences in experimental conditions, tissues, and analytical platforms. Furthermore, the RSRE analysis did not account for local nucleotide composition, and motif occurrence alone cannot establish regulatory activity.

Future studies combining aluminum exposure with immune-elicitor treatments could clarify whether these transcriptional similarities have functional consequences. Assessing flg22-induced reactive oxygen species production, MAPK activation, and pathogen resistance following aluminum exposure would help establish whether aluminum modifies plant immune responses. Promoter-reporter assays and genetic perturbation of CAMTA-family regulators could further clarify the regulatory significance of RSRE.

## 5. Conclusions

Our findings demonstrate the preferential upregulation of defense- and immune-associated genes in *Arabidopsis* roots across two experiments with different aluminum exposure conditions. We further identified substantial overlap with genes responsive to immune elicitors and enrichment of the RSRE motif among genes jointly upregulated by aluminum and flg22. Together, these findings broaden our understanding of aluminum-responsive transcription and provide a basis for investigating its relationship with plant immunity.

## Supplementary Materials

The following supporting information accompanies this article: Figure S1: Principal component analysis of aluminum-exposure RNA-sequencing datasets; Figure S2: Expression profiles of 38 core immunity response (CIR) genes; Figure S3: Sensitivity analyses of cross-stress transcriptomic correlations; Table S1: Dataset characteristics, sample metadata, and experimental comparisons; Table S2: Differential-expression results for representative aluminum-, stress-, and immunity-associated genes and sensitivity to fold-change thresholds; Table S3: Gene Ontology enrichment, immune-associated gene-set analyses, and sensitivity analyses; Table S4: Elicitor-response and CIR enrichment analyses; Table S5: Cross-stress transcriptomic comparisons and sensitivity analyses; Table S6: Rapid stress response element (RSRE) motif enrichment and sensitivity analyses; Supplementary Data S1: Complete immune-gene catalog and annotation evidence; Supplementary Data S2: Gene-level expression-decile assignments used in the RSRE analysis.

## Author Contributions

L.Z. contributed to methodology, software, data analysis, validation, visualization, and manuscript preparation. X.B. contributed to methodology, analysis, and manuscript preparation. Y.D., F.B., and M.T. contributed to methodology, resources, and manuscript revision.

Y.D. and V.D. secured funding, and F.B. contributed to supervision. V.D. conceived and supervised the study, developed the methodology, performed analyses, validated results, and drafted the manuscript. All authors reviewed and approved the final manuscript.

## Funding

This work was supported by the WKU-ISRG grant (ISRG2023032) and the International Frontier Interdisciplinary Research Institute of Wenzhou-Kean University (IFIRI-WKU) grant (KY20250604000450) awarded to Vishwa Deepak. Additional support was provided by a Wenzhou-Kean University grant (WB20220901000092) awarded to Yili Ding.

## Institutional Review Board Statement

Not applicable. This study exclusively analyzed publicly available plant transcriptomic datasets and did not involve human participants or animals.

## Informed Consent Statement

Not applicable.

## Data Availability Statement

The transcriptomic datasets analyzed in this study are publicly available from the NCBI Gene Expression Omnibus under accession numbers GSE189946, GSE147350, GSE213557, GSE270950, GSE87215, GSE87216, GSE108751, and GSE142747. Dataset characteristics and sample information are provided in Table 1 and Supplementary Table S1. Supporting numerical results are provided in Supplementary Tables S1–S6. Complete immune-gene catalog membership and supporting annotation evidence are provided in Supplementary Data S1, while gene-level expression-decile assignments for the RSRE analysis are provided in Supplementary Data S2. Additional information related to this study may be obtained from the corresponding author upon reasonable request.

## Supporting information

Zhang_Lifang_et_al_Supplementary_Files

## Acknowledgments

None

## AI disclosure

During the preparation of this work, the authors used large language models to assist with language editing and code refactoring. The authors reviewed and verified the content as needed and take full responsibility for the accuracy and integrity of the published work.

## Conflicts of Interest

The authors declare no conflict of interest.

## Notes

### Competing Interest Statement

The authors have declared no competing interest.

