## Supplementary material for "Genome-Wide Analysis Reveals an Immune-Response-Like Transcriptional Program in Aluminum-Exposed *Arabidopsis thaliana* Roots": Zhang_Lifang_et_al_Supplementary_Files: Supplementary Figures.pdf

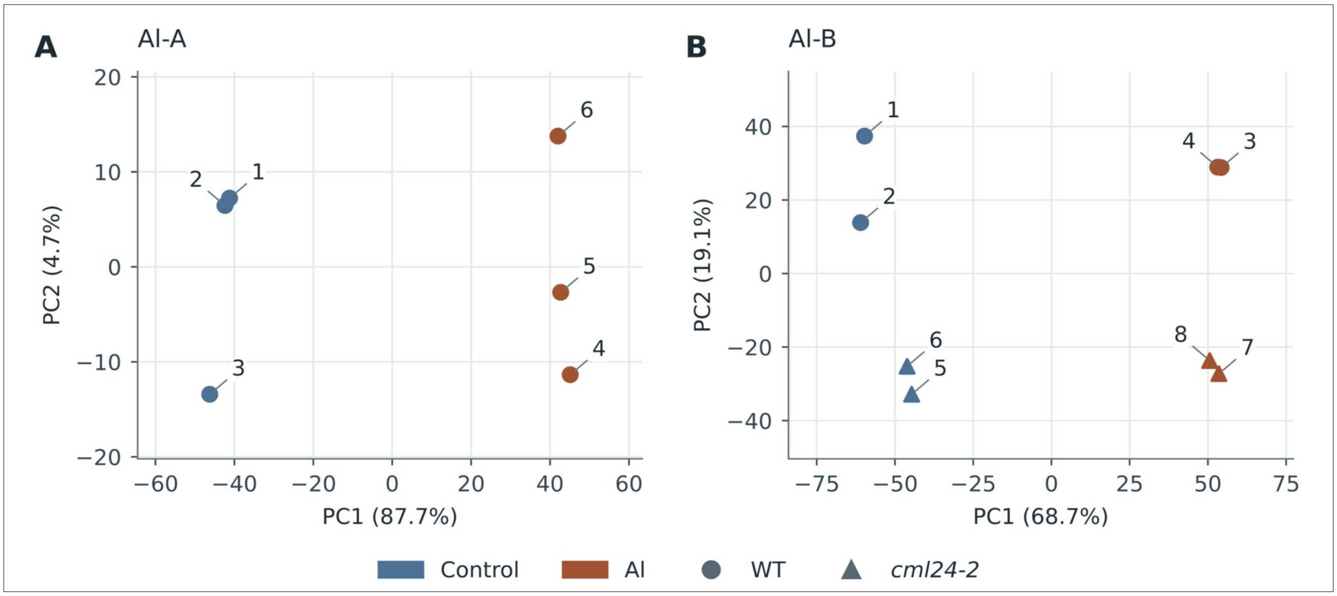


**Figure S1. Principal component analysis of aluminum-treated *Arabidopsis thaliana* root RNA-sequencing samples.** **(A)** Al-A (GSE189946; 25 μM $AlCl_3$, 3 h), comprising three control and three aluminum-treated Col-0 root-tip samples. **(B)** Al-B (GSE147350; 10 μM $AlCl_3$, 6 h), comprising wild-type (WT) and *cml24-2* root samples, with two biological replicates per genotype–treatment combination. PCA was performed separately for each dataset using centered, unscaled, blind variance-stabilized gene-level expression values from genes with at least 10 total estimated counts across libraries (21,520 genes in Al-A and 22,336 in Al-B). Colors indicate treatment, shapes indicate genotype, and numbers identify individual samples. Sample identities and quality-control metrics are provided in Supplementary Table S1.

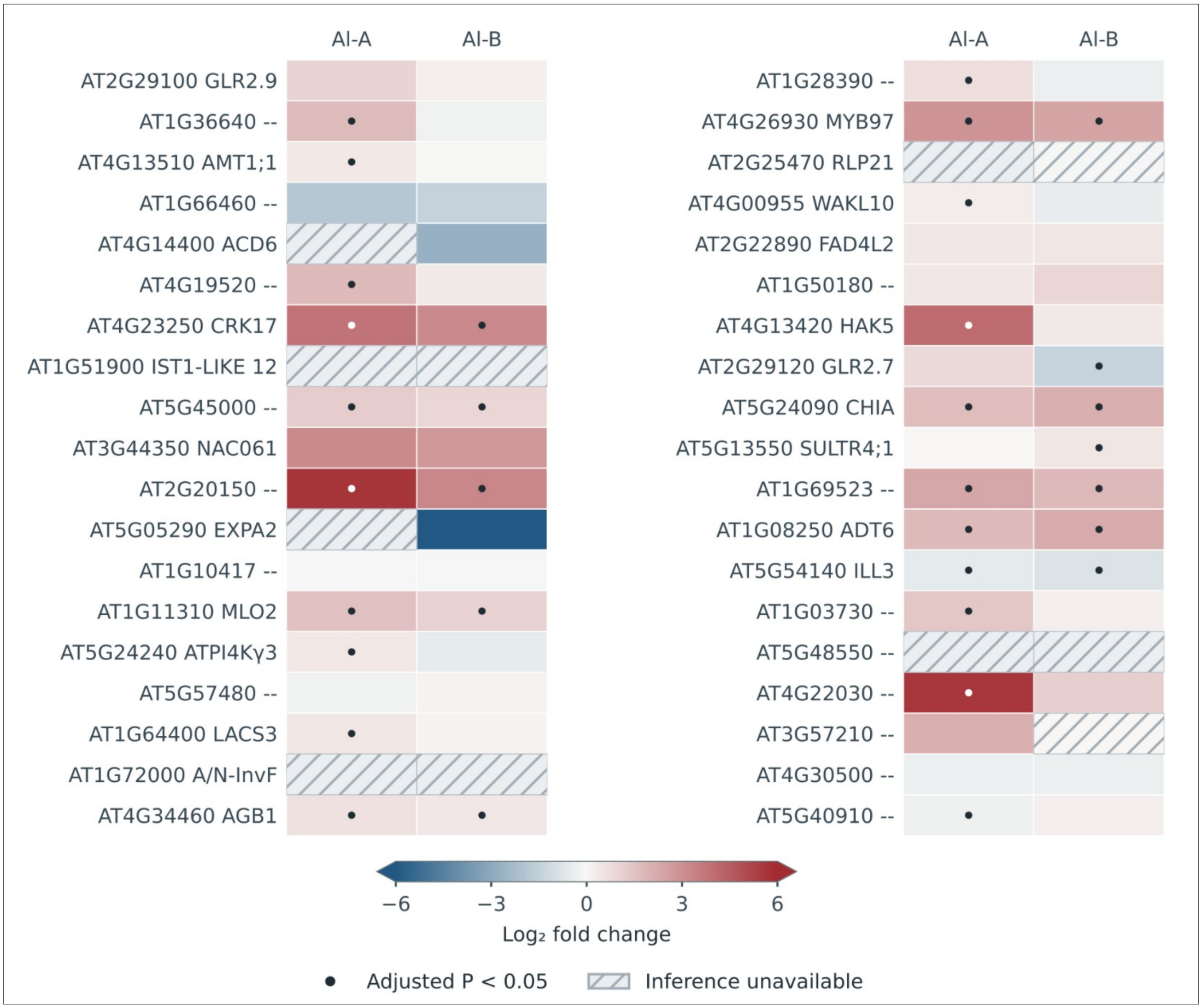


**Figure S2. Transcriptional responses of 38 literature-defined core immunity response (CIR) genes to aluminum exposure.** Genes are presented in the order of the original reference table, with 19 genes in each block. Colors represent unshrunken $\log_2$ fold changes in Al-A (GSE189946) and Al-B (GSE147350), with the color scale capped at ±6. Circles indicate adjusted $P < 0.05$. Hatched cells indicate unavailable statistical inference, with finite fold changes retained where available. Double dashes indicate genes without an assigned symbol in the reference table. Gene-level results are provided in Supplementary Table S4 (worksheet 04).

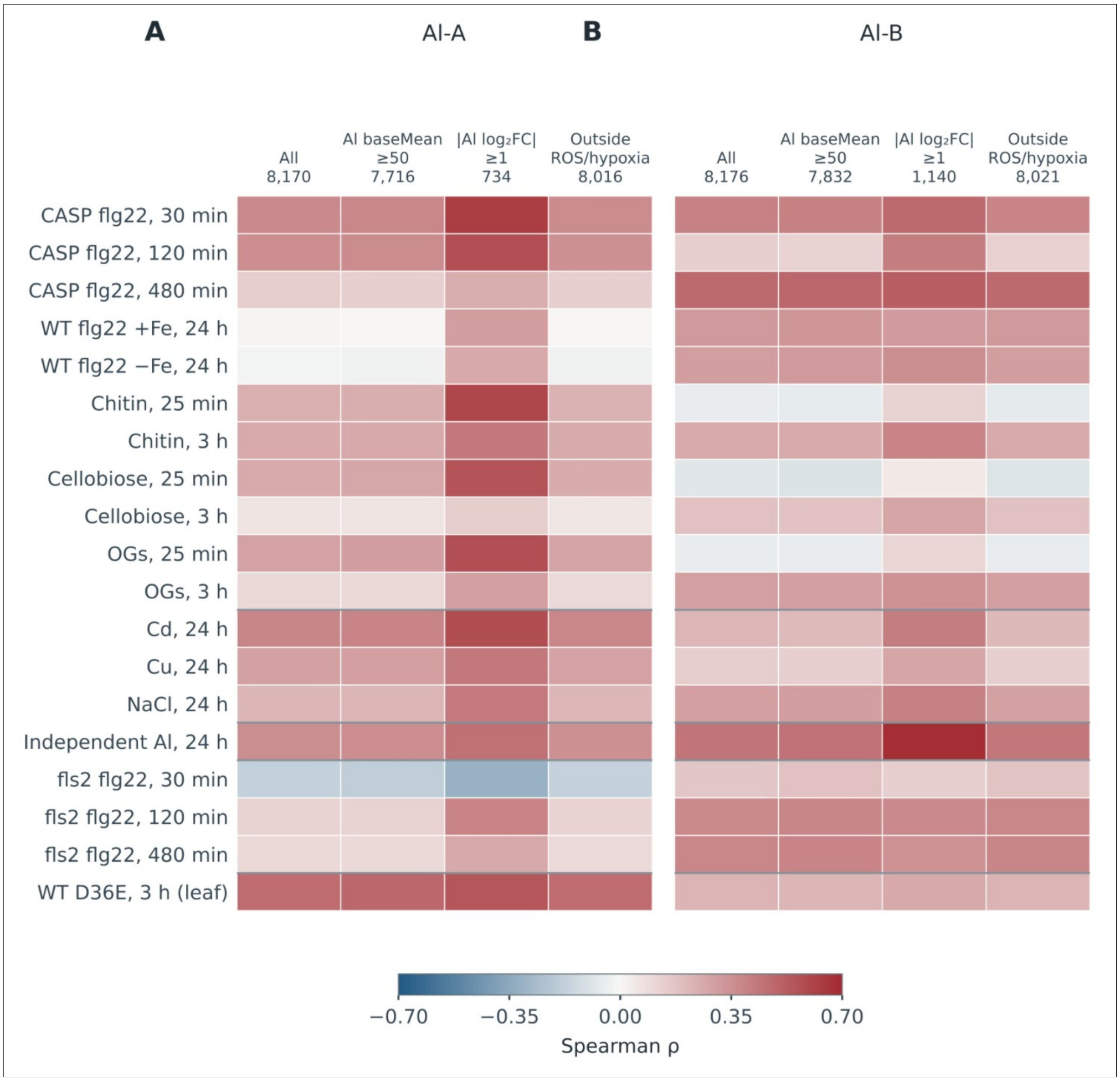



**Figure S3. Sensitivity of cross-stress transcriptional correlations to gene-selection criteria. (A,B)** Spearman rank correlations between aluminum-induced transcriptional responses in Al-A (GSE189946) and Al-B (GSE147350), respectively, and 19 external transcriptomic contrasts. Four gene subsets were examined: all eligible genes, genes with aluminum-dataset baseMean $\geq 50$, genes with absolute aluminum $\log_2$ fold change $\geq 1$, and genes outside the selected ROS and hypoxia annotations. Gene numbers are indicated above each column. The first 18 rows represent root comparisons, while the final row represents a supplementary wild-type *Pseudomonas syringae* D36E leaf comparison at 3 h (GSE142747). Red and blue indicate positive and negative correlations, respectively. Complete correlation coefficients are provided in Supplementary Table S5 (worksheet 01).
